# Release of SARS-CoV-2 Spike-containing Extracellular Vesicles upon Comirnaty mRNA Vaccine treatment and during COVID-19

**DOI:** 10.64898/2026.12.23.776363

**Authors:** Elena Hagelauer, Sophia Kieferle, Sophie Stopper, Melanie E. Schwämmle, Ramsha Masood, Dan Hu, Anneli Yilmaz, Simon Dreher, Jonas Stritzker, Bertram Bengsch, Cora Weigert, Irina Nazarenko, Michael Schindler

## Abstract

Extracellular vesicles (EVs) and enveloped viruses share striking structural similarities and partially overlapping biogenesis pathways, which can result in the incorporation of viral proteins into EVs. In particular, viral envelope glycoproteins can be presented on the surface of EVs, exerting immune-modulatory activity that impacts viral pathogenesis. However, the extent to which different viral glycoproteins are incorporated into EVs and the cellular factors regulating their release remain incompletely understood.

Here, we investigated the incorporation of Spike (S) proteins from different coronaviruses into EV-enriched fractions and identified the antiviral restriction factor tetherin (BST2/CD317) as a negative regulator of S-containing EV release. To extend these findings to a setting of vaccine-induced S expression, different cell lines and primary cells were treated *in vitro* with the Comirnaty mRNA vaccine. Both, cellular S expression and its detection in EV-enriched fractions varied substantially between cellular models. Finally, to assess the presence of circulating S-containing EVs during COVID-19 disease, EV-specific immunocapture was employed to analyze patient serum samples. Using this approach, EV-associated S was detected in patients with COVID-19, with its presence correlating with disease severity.

Together, these findings demonstrate that coronavirus S can be released from cells in an EV-associated manner following *in vitro* mRNA vaccine treatment and during COVID-19. This highlights the potential relevance of S-EVs in viral pathogenesis *in vivo*.

## Introduction

Multicellular organisms depend on intercellular communication, which is mediated through direct cell-to-cell contacts, soluble signaling molecules and the release of extracellular vesicles (EVs). EVs comprise a heterogeneous population of lipid-bilayered particles ranging from the nanometer to the micrometer scale that are released by virtually all cell types and lack the capacity for autonomous replication. They carry diverse biological cargo, including lipids, proteins and nucleic acids, and can originate from internal cellular compartments, from multivesicular bodies (exosomes) and from the plasma membrane (ectosomes) (1). Research on enveloped viruses has substantially contributed to the understanding of the cellular machinery involved in membrane remodeling, vesicle biogenesis and cargo sorting, revealing mechanistic similarities between viral budding and EV release (2–6). The overlap between viral and EV biogenesis pathways can result in altered EV composition and release during viral infections (2, 7, 8), including the incorporation of viral proteins into EVs (2, 9–11). The substantial overlap in size, composition and density between EVs and enveloped viral particles (12), however, also presents an important experimental challenge for distinguishing these populations reliably.

Among the viral proteins that can be incorporated into EVs are viral glycoproteins, which are embedded in the lipid envelope of virions and mediate essential steps of viral entry, including receptor engagement and membrane fusion. Due to their exposure on the virion surface, they are major targets for the host immune response, particularly neutralizing antibodies, and are subject to strong immune selection, with many viral glycoproteins being extensively glycosylated and undergoing frequent structural changes. Incorporation into EVs has been reported for glycoproteins from several viruses, including HIV-1 Env (13), herpesvirus glycoprotein B (14), respiratory syncytial virus F and G proteins (15), Ebola virus glycoprotein (EBOV GP) (9) and SARS-CoV-2 Spike (S) (16, 17). Importantly, such glycoprotein-containing EVs can have biological activity. EBOV GP- and SARS-CoV-2 S-containing EVs have antibody-decoy activity, thereby reducing the neutralizing capacity of antiviral antibodies (9, 16), while HIV-1 Env-containing EVs can enhance viral infection in human lymphoid tissue (13). Furthermore, SARS-CoV-2 S-pseudotyped particles have been shown to impair vascular endothelial function independent of authentic infection (18). Consistent with a potential pathogenic role of Spike beyond direct viral infection, extensive S protein deposits were detected in endothelial cells of SARS-CoV-2-induced vasculitic skin lesions, despite the absence of detectable viral particles (19). Together, these observations suggest that viral glycoproteins exert biological effects independently of viral particles and raise the possibility that their incorporation into EVs may contribute to immune evasion and pathogenesis.

Conversely, vesicle-associated viral antigens can also promote antiviral immune responses. Engineered EVs displaying SARS-CoV-2 antigenic fragments have been shown to induce a potent and broad immunity in experimental models (20), and EV-associated antigens were demonstrated to increase humoral and cell-mediated immune responses compared to their soluble counterparts (21). Hence, it stands to reason that viral glycoprotein-containing EVs can show a range of modulating effects, ranging from pro- to anti-viral effects.

Therefore, it is important to investigate which viral glycoproteins can be incorporated into EVs, the efficiency and cellular context of their incorporation, as well as the possible involvement of host factors that modulate their release.

The incorporation of SARS-CoV-2 S into EVs has been suggested, particularly in the context of bioengineered vesicles. However, many relevant aspects remain underexplored. Particularly, the extent to which S-EV release is cell type dependent, conserved among different coronavirus S proteins, how it compares to EV incorporation of other viral glycoproteins and which cellular factors regulate S-EV release is not known or incompletely understood. Furthermore, it remains enigmatic if S-EVs play a role in viral pathogenesis or in the context of vaccination. Here, we systematically investigated the incorporation of SARS-CoV-2 S into EVs across different cellular contexts, compared its incorporation with that of EBOV GP and extended our analysis to S proteins from other coronaviruses. Because vaccination with the Comirnaty mRNA vaccine results in cellular expression of membrane-anchored S, we assessed whether S-containing EVs are released following *in vitro* vaccine treatment of different cellular models. Finally, we analyzed the presence of S-containing EVs in serum from patients with varying COVID-19 disease severity, employing EV-specific immunocapture to clearly distinguish EV-associated S from potentially co-isolated viral particles.

## Material and Methods

### Cell Lines

Cell lines were kept in a humidified incubator at 37°C and 5% CO_2_ and passaged two to three times a week. HEK293T and HeLa cells were maintained in DMEM supplemented with 10% fetal calf serum (FCS) and 100 µg/ml Penicillin/Streptomycin (P/S). A549 cells were cultured in RPMI containing 10% FCS and 100 µg/ml P/S, while Caco-2 cells were grown in DMEM supplemented with 10% FCS, 1x non-essential amino acids (NEAA) and 100 µg/ml P/S. HeLa knockout cell lines were maintained in their culture medium supplemented with 1 µg/ml Blasticidin.

### Primary Cells

All primary cells were grown in a humidified incubator at 37°C and 5% CO_2_. Human foreskin fibroblasts (HFFs) (ATCC, #SCRC-1041) were grown in DMEM containing 5% FCS and 100 µg/ml P/S and passaged once a week. Experiments were performed during their passage number 20-40. Human umbilical vein endothelial cells (HUVECs) (Sigma-Aldrich, neonatal, pooled, 200P-05N) were cultured in Endothelial Cell Growth Medium (Sigma-Aldrich, 211-500) and used until passage number 15. Primary skeletal myoblasts were obtained, cultivated and differentiated as described here (22). In brief, human satellite cells were released from muscle biopsies by collagenase digestion and proliferated in GelTrex-(ThermoFisher Scientific) coated 15-cm dishes in cloning medium (α-MEM:Ham’s F-12 (1:1), 20% FCS, 1% chicken extract, 2 mM L-glutamine, 100 U/ml penicillin, 100 µg/ml streptomycin, 0.5 µg/ml amphotericin B). After two passages, CD56-expressing myoblasts were enriched by magnetic bead cell sorting (Miltenyi Biotech). Differentiation into myotubes was achieved through serum deprivation by culturing confluent myoblasts for at least 7 days in fusion media (α-MEM, 2 mM L-glutamine, 50 µM palmitate, 50 µM oleate (complexed to BSA with a final BSA concentration of 1.6 mg/ml in medium), 100 µM carnitine) with or without addition of 100 ng/ml insulin-like growth factor (Sigma-Aldrich, I3769).

### Antibodies

Antibodies used in this study are listed in *Table 1* and *Table 2*. Furthermore, an ACE2-Fc fusion protein was used, to detect SARS-CoV-2 S in flow cytometry (23).

**Table 1.** Primary Antibodies.

| **Primary Antibody Target** | **Fluorescent tag** | **Species** | **Dilution** | **Application** | **Reference number** | **Company** |
|---|---|---|---|---|---|---|
| EBOV GP | - | rabbit serum | 1:2000 | WB | (9) | N/A |
| SARS-CoV/SARS-CoV-2 Spike [1A9] | - | mouse | 1:500 / 1:200 | WB / IF | GTX632604 | GeneTex |
| Flotillin-1 [D2V7J] | - | rabbit | 1:1000 | WB | 18634T | Cell Signaling |
| CD81 [B11] | - | mouse | 1:200 | WB | sc-166029 | Santa Cruz |
| HSP90 alpha/beta [F-8] | - | mouse | 1:200 | WB | sc-13119 | Santa Cruz |
| GAPDH | - | rat | 1:1000 | WB | 607902 | BioLegend |
| V5 | - | rabbit | 1.5000 | WB | ab9116 | Abcam |
| Actin | - | mouse | 1:1000 | WB | A3853 | Sigma-Aldrich |
| Tetherin/BST2 | - | rabbit | 1:1000 | WB | 13560-1-AP | Proteintech |
| CD56 | PE | mouse | 1:10 | FC | 555516 | BD Biosciences |

**Table 2.** Secondary Antibodies.

| **Secondary Antibody Target** | **Fluorescent tag** | **Species** | **Dilution** | **Application** | **Reference number** | **Company** |
|---|---|---|---|---|---|---|
| Mouse IgG | IRDye 680 RD | Goat | 1:15000 | WB | 926-68070 | Li-cor Bioscience |
| Mouse IgG | IRDye 800 RD | Goat | 1:15000 | WB | 926-32210 | Li-cor Bioscience |
| Rabbit IgG | IRDye 680 RD | Goat | 1:15000 | WB | 926-68071 | Li-cor Bioscience |
| Rabbit IgG | IRDye 800 RD | Goat | 1:15000 | WB | 926-32211 | Li-cor Bioscience |
| Rat IgG | IRDye 800 RD | Goat | 1:15000 | WB | 926-32219 | Li-cor Bioscience |
| human IgG | PE | Goat | 1:200 | FC | 109-116-170 | Jackson Immunoresearch |
| mouse IgG | Alexa488 | Goat | 1:2000 | IF | A11001 | Invitrogen |

### Expression Plasmids

Two different types of expression vector types were used in this study. The first, pCG-IRES-GFP, encodes a bicistronic mRNA, with GFP translation mediated by a separate internal ribosome entry site (IRES). The second, pWPXLd, is a second-generation lentiviral transfer vector expressing the gene of interest fused to eGFP. S-GFP fusion proteins were generated by PCR amplification of the coding sequences of SARS-CoV S, batCoV RaTG13 S and hCoV-229E S with primers that introduce 5’-BamHI and 3’-MluI restriction sites, allowing in-frame insertion of the respective S coding sequence into the GFP open reading frame of pWPXLd. The chimeric protein comprising the SARS-CoV-2 S1 and EBOV GP2 subunit was generated by amplifying the respective domains by PCR, introducing 5’-XbaI and 3’-SmaI (S1) or 5’-SmaI and 3’-MluI (GP2) restriction sites, enabling their assembly and insertion into the pCG-IRES-GFP backbone. Expression plasmids encoding V5-tagged SARS-CoV S, SARS-CoV-2 S, MERS-CoV S and EBOV GP were generated by PCR amplification of the coding sequences, followed by cloning into the pCG-IRES-GFP backbone via the XbaI and MluI restriction sites. All expression plasmids used in this study are listed in *Table 3*.

**Table 3.**
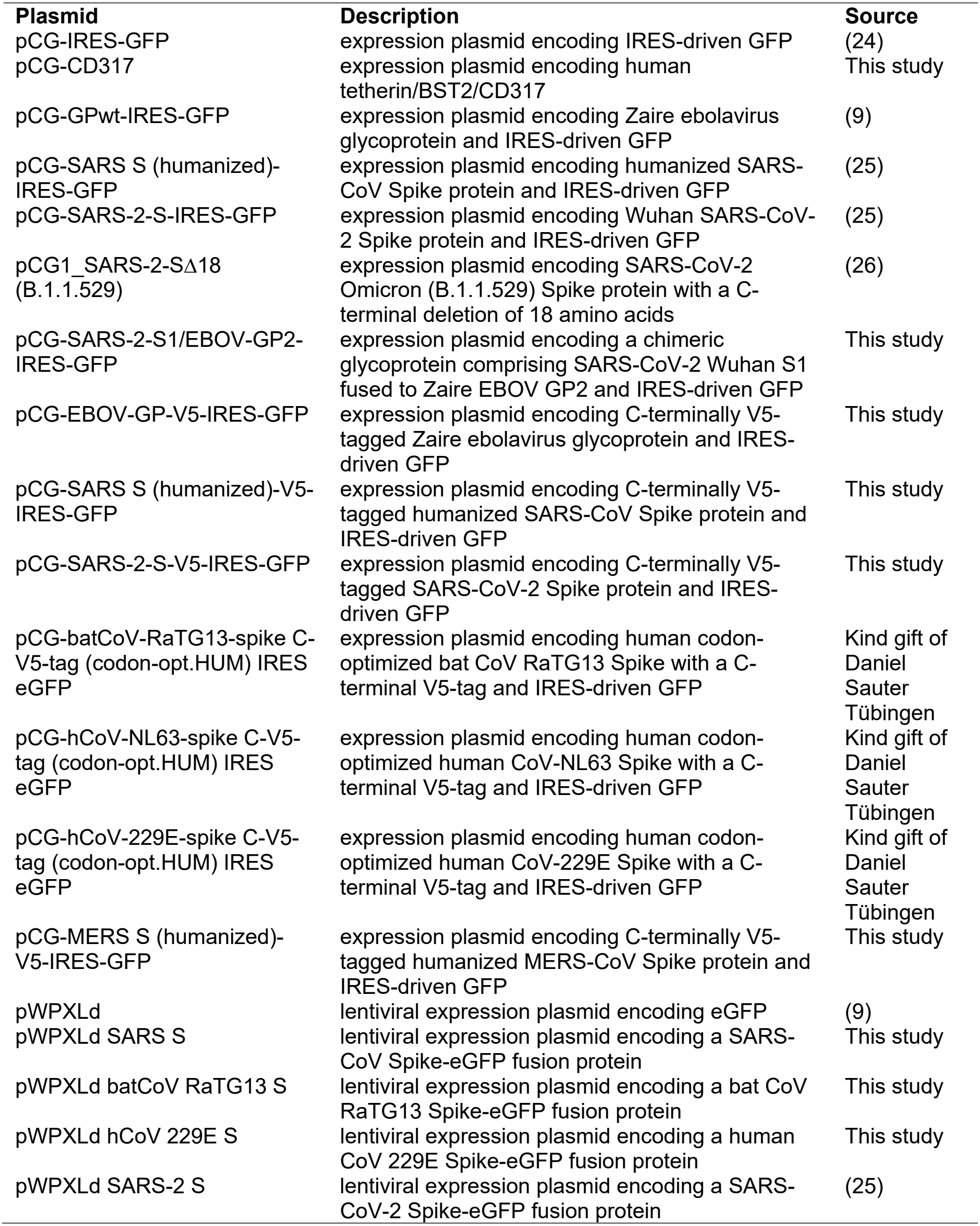
Expression plasmids.

### Plasmid Transfection

Cells were seeded 16-20 hours prior to transfection in a 6-well plate format. Per well 2 µg plasmid DNA was transfected. For tetherin co-transfection experiments 1.9375 µg plasmid encoding the Spike proteins and 0.625 µg tetherin-expressing or GFP-only expressing plasmid was transfected. HEK293T cells were seeded at a density of 7x10^5^ cells per well and transfected using polyethylenimine (PEI). A549, Caco-2 and HeLa cells were seeded at a density of 3x10^5^ cells per well and transfected using jetPrime(R) (Polyplus). If not stated otherwise, supernatant and cells were harvested 48 hours post medium change.

### PEI transfection

The DNA was diluted in 100 µl Opti-MEM and mixed with 100 µl Opti-MEM containing 6 µl PEI (DNA:PEI ratio 1:3). Following an incubation of 15 min at room temperature (RT) the mix was added dropwise to the cells. Medium was changed 6 or 16 hours post transfection to DMEM supplemented with 2% FCS and 100 µg/ml P/S.

### JetPrime(R) transfection

The DNA was diluted in 200 µl jetPrime buffer, vortexed and mixed with 4 µl jetPrime reagent (DNA:jetPrime reagent ratio 1:2). Following an incubation of 10 min at RT the mix was added dropwise to the cells. Medium was changed 4 hours post transfection to DMEM supplemented with 2% FCS and 100 µg/ml P/S.

### Comirnaty mRNA Vaccine Treatment in vitro

For vaccine treatment experiments, the bivalent Comirnaty Original/Omicron BA.4-5 formulation (15/15 µg) or the monovalent Comirnaty JN.1 formulation (30 µg) (BioNTech Manufacturing GmbH, Mainz, Germany) was used. Cells were seeded 16-20 hours before treatment in a 6-well plate format at a density indicated in *Table 4*. Myoblasts were treated 8-10 days post seeding (passage 1 after enrichment, passage 3 after isolation) at a confluency of approximately 90%, while myotubes were treated 7 days after initiating differentiation. Shortly before mRNA vaccine treatment, the medium of the cells was changed to their respective FCS-free culture medium. The mRNA was diluted in 200 µl Opti-MEM and added dropwise to the cells. Vaccine-treated cells were incubated 30 min at 37°C, then 2% FCS was added to each well, without removing the inoculum. In the case of myoblasts and myotubes, no FCS was supplemented after vaccine treatment. For HUVECs the medium was changed before vaccine treatment to FCS-free DMEM and after 30 min incubation the same amount of Endothelial Cell Growth Medium (Sigma-Aldrich, 211-500) was added. 48 hours post treatment the cells and supernatant were harvested.

**Table 4.** Cell seeding densities for mRNA vaccine treatment.

| **Cell lines** | **Cell seeding density [x10<sup>5</sup> cells/ml]** | **Primary cells** | **Cell seeding density [x10<sup>5</sup> cells/ml]** |
|---|---|---|---|
| A549 | 1.5 | HFF | 1 |
| Caco-2 | 1.5 | HUVEC | 1 |
| HEK293T | 3 | Skeletal myoblasts | 0.05 |
| HeLa | 1.5 | Skeletal myotubes | differentiated from myoblasts |

### Cell Harvesting

Cells were washed with PBS and detached using accutase (Invitrogen) incubation at 37°C for 5-10 min. For HEK293T cells alternatively detachment with PBS or trypsin for 5 min at RT was applied. Accutase treatment was stopped by addition of PBS, while trypsin treatment was stopped with DMEM containing 10% FCS. Detached cells were pelleted by centrifugation at 400 x g, 7 min and washed once with PBS. Cells were then either lysed and processed for Western blotting or fixed and stained for flow cytometry.

### Cell lysate preparation

The cell pellet was resuspended in ice-cold RIPA buffer (140 mM NaCl, 10 mM Tris-HCl, 1 mM EDTA, 0.5 mM EGTA, 0.1% (w/v) Na-Deoxycholate, 0.1% (w/v) SDS, 1% (v/v) Triton X-100 in H_2_O, pH 7.4) freshly supplemented with a protease inhibitor cocktail (Sigma-Aldrich) and lysed on ice for at least 20 min. Insoluble cellular components were removed by centrifugation at 15,000 x g for 10 min at 4°C. The remaining supernatant was mixed with 6x SDS loading buffer and heated at 95°C for 5 min. Cell lysates were stored at -20°C until further processing.

### Cell fixation

Cells were fixed with 2% paraformaldehyde (PFA) for 15 min at RT. Then they were washed twice with PBS and stored at 4°C until flow cytometry staining and analysis.

### Extracellular Vesicle (EV) Enrichment from Cell Culture Supernatant

Conditioned cell culture supernatant was cleared from cells, cellular debris and large apoptotic bodies by centrifugation at 2,600 x g for 10 min. Afterwards, the cleared supernatant was centrifuged at 21,000 x g for 2 hours at 4°C to enrich larger EVs. The new supernatant was collected and processed by ultracentrifugation at 100,000 x g for 2 hours at 4°C to enrich smaller EVs. The resulting pellets were differently processed depending on the analysis method which will be discussed in their respective method section. Of note, since viral glycoproteins were mostly detected in larger EVs (9) (Supplementary Fig. 1), enrichment at 21,000 x g was used for cell culture experiments.

### EV Enrichment from Human Serum

Biobanking was approved after approval by the local IRB (Ethics committee of the Albert-Ludwigs-Universität, Freiburg, Germany; no. 322/20) and the study was performed in accordance with the Declaration of Helsinki (1975). Blood samples were collected from COVID-19 patients presenting with mild, moderate or severe disease courses, as well as from control subjects without a history of COVID-19 infection, using serum collection tubes (Sarstedt). Mild disease was defined by symptoms without respiratory insufficiency, moderate disease by COVID-19-associated pneumonia with low supplemental oxygen requirements and severe disease by respiratory insufficiency requiring high oxygen supplementation or ventilatory support and admission to the intensive care unit. Following collection, samples were centrifuged at 500 x g for 10 min at RT. Serum was subsequently aliquoted and stored at -80°C until further processing.

For EV enrichment, serum samples were centrifuged at 5,000 x g for 30 min at 4°C. Subsequently, 150 µL of serum was diluted with 450 µL of ice-cold PBS and passed through a 0.22 µm filter. A volume of 500 µL of the filtered, diluted serum was then subjected to size-exclusion chromatography (SEC) using qEVoriginal SEC columns (35 nm, 1^st^ generation, IZON Science Ltd.), with a void volume of 3 mL. Seven fractions (Fr1-Fr7), each with a volume of 500 µL, were collected and stored at -80°C until further analysis.

### Nanoparticle tracking analysis (NTA)

The mean diameter and concentration of released particles was assessed by NTA. EV pellets were resuspended in 500 µl PBS and stored at 4°C for up to one week until analysis using a ZetaView instrument (Particle Metrix, kindly provided by Prof. Ruth Ley, Max Planck Institute for Biology, Tübingen). Prior to measurement, samples were diluted in filtered dH_2_O and analyzed at 11 positions throughout the measurement chamber at RT. Measurements were performed at a frame rate of 30 frames/s, with a camera gain of 28.8 and a shutter setting of 100. Particle detection parameters were set to a minimum brightness of 30 and a particle area ranging from 10 to 1000. Particle concentrations and size distributions were calculated using the ZetaView software version 8.05.11. SEC fractions from patient samples were analyzed using the ZetaView TWIN PMX120 instrument (Particle Metrix). Samples were diluted to a final volume of 1 ml using 0.1x DPBS and analyzed at 23-24°C using the following instrument settings: sensitivity 80%, shutter 100, minimum brightness 30 and particle size range 10-1000.

### Transmission electron microscopy (TEM)

EV morphology, cleanliness and intactness of the preparation was analyzed by TEM. The EV pellet was resuspended in 30 µl PBS and directly further processed. 15 µl of the resuspended sample was placed directly onto a copper, carbon coated glow-discharged grid for electron microscopy (Electron Mircoscopy Sciences, Hatfield, PA, USA), grid on drop method. After adsorption, the grid was washed three times in 50 µl double distilled water and negatively stained in 50 µl 1% aqueous uranyl acetate. All solutions were centrifuged for 10 min at 16,000 x g. The grid was examined using a Zeiss LIBRA 120 transmission electron microscope (Carl Zeiss, Oberkochen, Germany) operating at 120 kV.

### MACSPlex EV Kit

Fractions Fr2, Fr3 and Fr4 obtained from patients with mild or severe COVID-19, as well as from control subjects, were analyzed in duplicate using the MACSPlex EV Kit (Miltenyi Biotec). PBS served as a blank control. The assay was performed according to the protocol provided by the supplier, using the overnight incubation procedure in 1.5 mL tubes. For each sample, 10,000 events were acquired using a BD Accuri^TM^ C6 flow cytometer and subsequently analyzed with FlowJo^TM^ software (version 10.10.0, BD Life Sciences). Median fluorescence intensity (MFI) values were corrected for background fluorescence by subtracting the respective PBS control values and normalized to the particle concentration.

### SDS Polyacrylamide Gel Electrophoresis (PAGE) and Western Blot Analysis

Cell lysates and EV samples prepared for Western blotting were reheated at 95°C for 5 min and proteins were separated according to size by SDS-PAGE using 10% or 12% acrylamide gels and SDS running buffer (25 mM Tris-Base, 192 mM glycine, 0.1% SDS in dH_2_O, pH 8.3). As size reference the PageRuler Prestained Protein Ladder (Thermo Fisher) was used. Proteins were transferred onto PVDF membranes by wet blotting at 80 V for 2 hours. PVDF membranes were beforehand activated with methanol for 15 sec and equilibrated in transfer buffer (25 mM Tris-Base, 192 mM glycine, 20% methanol in dH_2_O). After membrane blocking with 5% milk in TBS for 1 hour, primary antibodies were incubated overnight at 4°C or at RT for 2 hours. Membranes were then washed 3 times for 10 min with TBS-T (TBS supplemented with 0.1% Tween 20). The fluorescently-labelled secondary antibodies were incubated for 1 hour at RT and membranes were again washed with TBS-T. Protein signal was detected with the Odyssey Fc imaging system (LI-COR) using an exposure time of 2 min. Used primary and secondary antibodies including their working dilution are listed in the “Antibodies” method section (*Table 1, 2*).

### Flow Cytometry

Fixed cells were incubated with the primary antibody diluted in FACS buffer (PBS supplemented with 1% FCS) for 30 min - 1 hour at 4°C. After washing the cells two times with FACS buffer they were incubated with the fluorescently-labelled secondary antibody diluted in FACS buffer for 30 min at 4°C. The cells were again washed two times with FACS buffer and then acquired using the MACS Quant VYB (Miltenyi). Data was analyzed with the FlowLogic software. Primary and secondary antibodies and their respective working dilutions are listed in the “Antibodies” method section (Table 1, 2).

### Cytokine Quantification

Cytokine concentrations in cell culture supernatants were quantified using the LEGENDplex™ Human Anti-Virus Response Panel (BioLegend) according to the manufacturer’s instructions with minor modifications. The panel detects IFN-α2, IFN-β, IFN-γ, IFN-λ1, IFN-λ2, IL-1β, IL-6, IL-8, IL-10, IL-12p70, TNF-α, IP-10, and GM-CSF. Cell culture supernatants from skeletal myotubes treated with Comirnaty for 48 h were pre-cleared by centrifugation at 2,600 x g for 10 min and stored at -20°C until analysis. The assay was performed in V-bottom 96-well plates. For each sample, 25 µl assay buffer and 25 µl undiluted, pre-cleared cell culture supernatant were added per well. For generation of the standard curve, the supplied standard cocktail was serially diluted 1:4 in assay buffer to obtain concentrations ranging from 10,000 to 2.4 pg/ml. The premixed capture bead suspension was vortexed for at least 30 s, and 25 µl was added to each well. Plates were sealed and incubated for 2 hours at RT with shaking at 350 rpm. Beads were pelleted by centrifugation at 250 x g for 5 min using a swinging-bucket rotor. Supernatants were discarded and beads were washed with 120 µl 1x wash buffer. Subsequently, 25 µl biotinylated detection antibody solution was added to each well, and plates were incubated for 1 hour at RT with shaking at 350 rpm. Thereafter, 25 µl streptavidin-phycoerythrin (SA-PE) was added, followed by incubation for an additional 30 min at RT in the dark with shaking at 350 rpm. Beads were washed twice with 120 µl 1x wash buffer before analysis by flow cytometry. Individual bead populations were identified using FSC and APC, and PE mean fluorescence intensities (MFIs) were determined according to the manufacturer’s gating strategy. Standard curves were generated using a five-parameter logistic (5PL) nonlinear regression model, and cytokine concentrations were calculated from the corresponding PE MFIs and expressed as pg/ml. Cytokines for which concentrations were below the assay detection limit in the majority of donors were excluded from further analysis (IFN-α2, IFN-β, IFN-γ, IP-10 and TNF-α).

### Immunofluorescence (IF) Microscopy

Cells were fixed inside the plates with 2% PFA for 15 min at RT and washed 3 times with PBS. Then they were gently permeabilized for 10 min at RT with 0.2% saponin in PBS. After blocking with 10% normal goat serum (NGS) in 0.2% saponin in PBS for 1 h at RT, the cells were washed 3 times with FACS buffer and incubated with the primary antibody diluted in 0.1% saponin in PBS for 1 hour at RT. Again, the cells were washed 3 times with 0.1% saponin in PBS and the secondary antibody was diluted in 0.1% saponin in PBS and added. After an incubation period of 1 hour at RT the cells were washed 3 times with 0.1% saponin in PBS. Nuclei were stained using DAPI (0.1 µg/ml) at RT for 10 min and the cells were washed once more with PBS before image acquisition with the Cytation 3 (Biotek) at a 4x magnification.

### SARS-CoV-2 Spike ELISA

For the analysis of SARS-CoV-2 Spike protein, 100 µL of fractions Fr2, Fr3, Fr4 and Fr6 (used as a control) obtained from patients with mild, moderate or severe COVID-19, as well as from control subjects, were either directly analyzed or mixed with 20 µL of MACSPlex buffer and 15 µL of capture beads from the MACSPlex EV Kit (Miltenyi Biotec). Samples were incubated overnight at 450 rpm and RT. On the following day, 500 µL of MACSPlex buffer was added to each sample, followed by centrifugation at 3,000 x g for 5 min at RT. Subsequently, 500 µL of the supernatant was transferred to a fresh tube and designated as the non-EV particle fraction, whereas the remaining bead-containing suspension was considered the EV-enriched fraction. Both fractions were subsequently analyzed for SARS-CoV-2 Spike protein using an ELISA kit (Abbexa Ltd.), following the protocol provided by the manufacturer.

### Fibrinogen beta and IgG ELISAs

Levels of fibrinogen beta and SARS-CoV-2 Spike protein serological IgG were analyzed in the pooled SEC fractions 2-4 from patients with mild, moderate or severe COVID-19 by ELISAs, according to the protocols provided by the suppliers (#EKX-J798S9-96, Nordic Biosite; #20154, Cell Signaling).

### Flow cytometry analysis of Tetraspanin 8

To analyze Tetraspanin 8 (Tspan8) expression on plasma-derived EVs, 20 µL of EVs from patients with mild, moderate or severe COVID-19 were diluted in 80 µL PBS and incubated with 3 µL latex beads (Life Technologies) for 75 min at RT. To block residual aldehyde and sulfate groups, 100 µL of 1 M glycine/PBS was added, followed by incubation for 30 min at RT. Subsequently, samples were centrifuged at 10,000 x g for 2 min at RT and the supernatant was discarded. The bead pellet was washed twice with 3% BSA/PBS and stained with hTspan8-PE antibody (R&D Systems) for 1 hour at 4°C. Following two washing steps, the beads were resuspended in 300 µL of 3% BSA/PBS for flow cytometry analysis. For each sample, 100,000 events were acquired using a BD Accuri^TM^ C6 flow cytometer and analyzed by BD CSampler^TM^ software.

### Software and Data Analysis Tools

GraphPad Prism 11.0.1 was used for overall data visualization and statistical analysis. Western blot images were processed and quantified with Image Studio (LI-COR). Flow cytometry data was analyzed using the FlowLogic (Inivai) software or the BD CSampler^TM^ software. Microscopy images were edited with ImageJ. Figures were generated with CorelDRAW 2026 and biological icons for figures are provided from BioRender.com.

## Results

### SARS-CoV-2 Spike (S) and EBOV GP are differentially associated with EV-enriched fractions

Viral glycoproteins, i.e. the Ebola virus (EBOV) GP, can be incorporated into extracellular vesicles (EVs) termed virosomes and play an important role in viral immune evasion and potentially pathogenicity (9, 13–17). We therefore aimed to assess if SARS-CoV-2 S is incorporated into EVs and to compare the characteristics and release of EV-enriched fractions from HEK293T cells expressing SARS-CoV-2 S or EBOV GP. To investigate this, we transfected HEK293T cells to express SARS-CoV-2 S or EBOV GP. Since EBOV GP-containing virosomes were previously shown to be enriched by centrifugation at 21,000 xg (9), we focused on this EV fraction to allow a direct comparison between the two viral glycoproteins. Cell culture supernatants were cleared of cellular debris, and EV-enriched fractions were obtained by centrifugation at 21,000 x g to pellet larger EVs and supernatant containing vesicles, hereafter referred to as 21K EVs. These EV-enriched fractions were characterized by nanoparticle tracking analysis (NTA), transmission electron microscopy (TEM) and Western blotting (Fig. 1).

**Figure 1.**
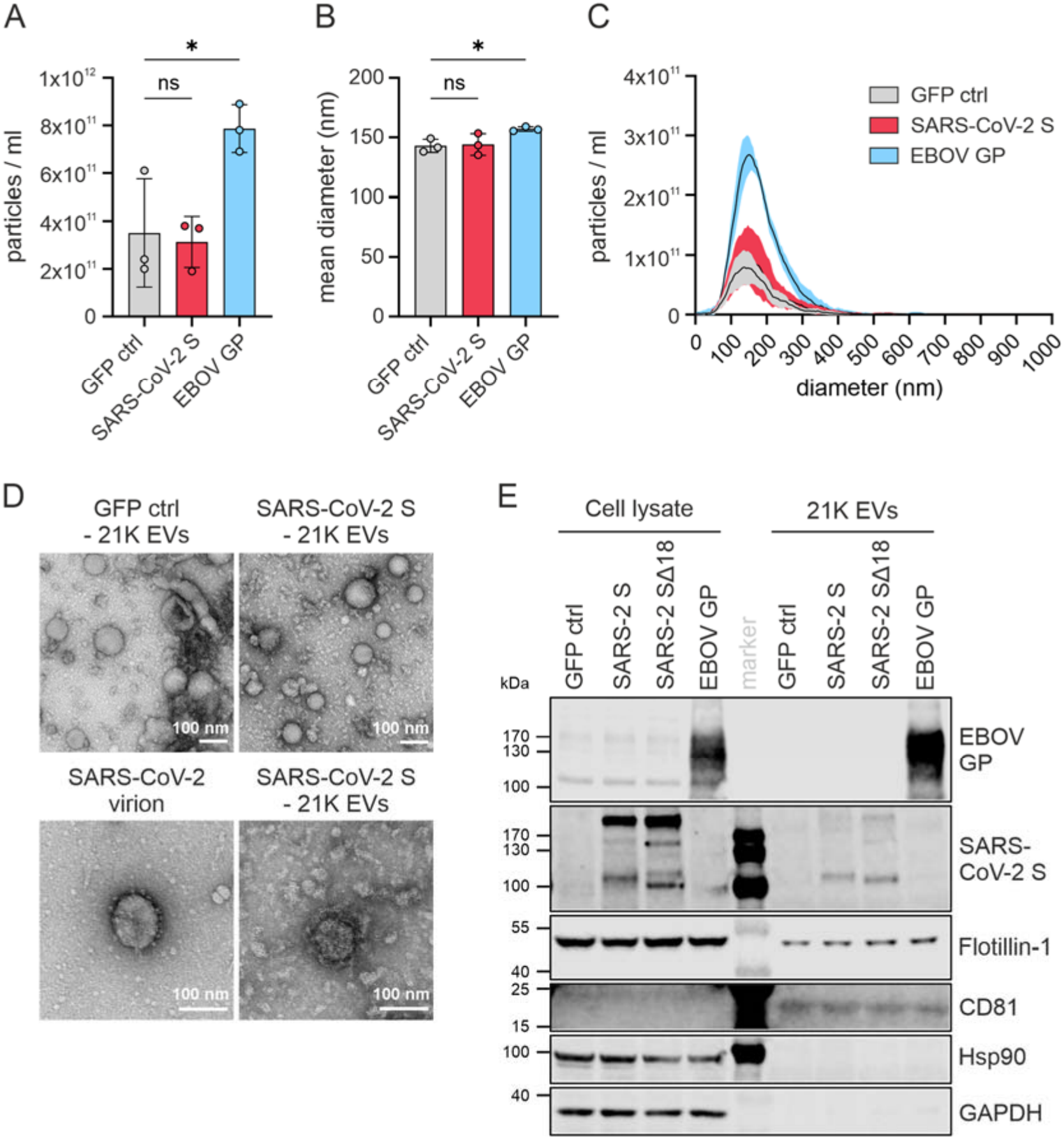
Extracellular vesicle (EV) characterization of SARS-CoV-2 Spike (S)- or Ebola virus (EBOV) glycoprotein (GP)-expressing HEK293T cells. HEK293T cells were transfected with expression plasmids encoding GFP, SARS-CoV-2 S, or EBOV GP. At 48 h post transfection, cell culture supernatants were collected, pre-cleared, and centrifuged at 21,000 x g for 2 h at 4°C. The resulting 21K EV-enriched fractions were analyzed by **(A-C)** nanoparticle tracking analysis (NTA), **(D)** transmission electron microscopy (TEM), and (E) Western blotting. **(A, B)** NTA data are presented as mean +/- SD from n=3 independent experiments. Statistical significance was determined by two-way ANOVA followed by Dunnett’s multiple-comparison test (*p<0.05). **(C)** Particle size distributions are shown as smoothed mean +/- SD from n=3 independent experiments. **(D)** Representative TEM images of 21K EV-enriched fractions. A SARS-CoV-2 virion isolated from the supernatant of infected Caco-2 cells is shown for comparison. **(E)** Western blot analysis of cell lysates and 21K EV-enriched fractions. Shown is a representative Western blot from n=2 independent experiments.

NTA revealed that EBOV GP, but not SARS-CoV-2 S expression increased the total amount of particles in the supernatants compared to GFP-expressing control cells (Fig. 1A). Additionally, EBOV GP expression resulted in an increased mean particle diameter from 143 nm to 157 nm and a shift in the particle size distribution towards larger particles (Fig. 1B and C). In contrast, particle size distribution remained largely unchanged upon SARS-CoV-2 S expression. TEM revealed EV-like structures in 21K EV fractions prepared from HEK293T cells transfected to express GFP as well as SARS-CoV-2 S (Fig. 1D). Of note, some EVs present in SARS-CoV-2 S 21K EVs were decorated with S-glycoprotein like structures, similar to SARS-CoV-2 virion preparations. We therefore analyzed cell lysates and 21K EV fractions from HEK293T cells transfected to express SARS-CoV-2 S or EBOV GP via Western blot (Fig. 1E) and found that EBOV GP, as expected, is robustly detectable in the EV fraction. Similarly, SARS-CoV-2 S and a C-terminally truncated mutant (SΔ18), known to be re-directed to the plasma membrane (27), were detected in 21K EV fractions, together with the EV-markers CD81 and Flotillin-1. Together, the results suggest that SARS-CoV-2 S is found in 21K EV-enriched fractions released from transfected HEK293T cells, even though it does not seem to actively change the concentration and the diameter of EVs secreted from these cells.

### Spike (S) proteins from highly diverse coronaviruses are detected in EV-enriched fractions

We next analyzed whether EV incorporation is a feature specific for SARS-CoV-2 or conserved throughout different coronavirus Spike (S) proteins. For this, HEK293T cells were transfected to express V5-tagged S from different coronavirus species, including seasonal human CoVs NL63 and 229E, the bat CoV RaTG13, Middle East respiratory syndrome (MERS) CoV as well as SARS CoV (Fig. 2). EBOV GP was used as a positive control and we generated a chimera between the SARS-CoV-2 S1 subunit and the GP2 region of EBOV GP, hypothesizing that the GP membrane-anchoring and intracellular region might facilitate extracellular glycoprotein release. When analyzing 21K EV-enriched fractions of supernatants from the transfected HEK293T cells, we could detect S in all of them at comparable levels. In contrast to our hypothesis, the S1/GP2 chimera was detected at rather low levels in the 21K EV fraction, suggesting that replacement of the SARS-CoV-2 S membrane-anchoring region with the corresponding EBOV GP region did not enhance its extracellular recovery under the conditions examined (Fig. 2A). Furthermore, for some of the CoV S proteins (bat CoV RaTG13, hCoV 229E, SARS-CoV, SARS-CoV-2), we generated plasmids that express S-GFP fusions, allowing us to visualize S localization and structures by superresolution microscopy. In transfected HeLa cells, we observed membrane associated S that partially reached out in filamentous structures and smaller vesicle-like protrusions that could resemble S containing EVs (Fig. 2B). Together, these findings demonstrate that S proteins from diverse coronaviruses can be recovered in 21K EV-enriched fractions, indicating that their release seems to be a conserved feature of highly diverse coronavirus S proteins.

**Figure 2.**
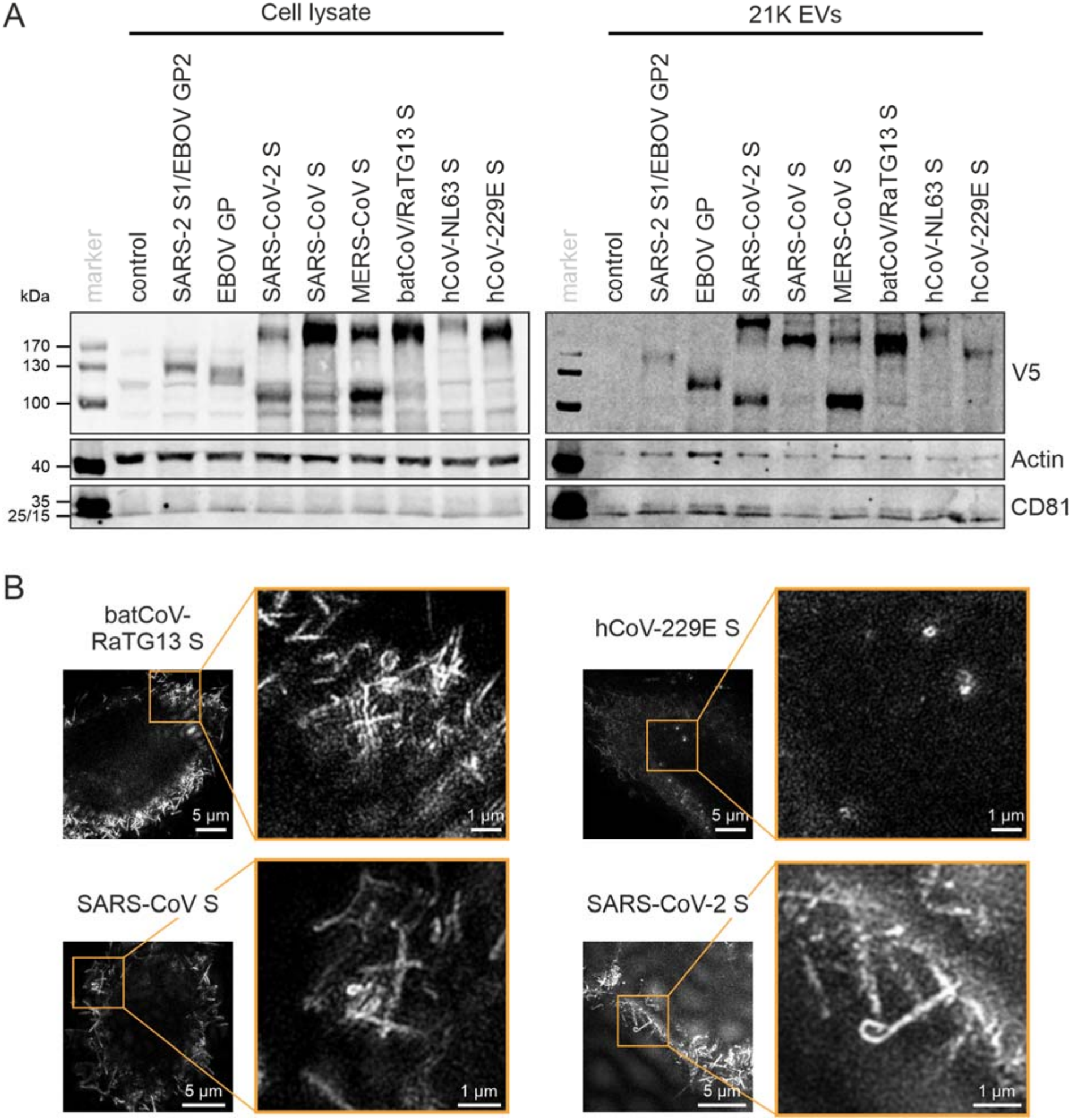
Spike (S) proteins from different coronaviruses (CoVs) are detected in 21K EV-enriched fractions. **(A)** HEK293T cells were transfected with plasmids encoding the indicated coronavirus S proteins or EBOV GP. At 48 h post transfection, cells and cell culture supernatants were collected. Cells were lysed, while supernatants were pre-cleared and centrifuged at 21,000 x g. Cell lysates and the resulting 21K EV-enriched fractions were analyzed by Western blotting. Representative blots from n=3 independent experiments are shown. **(B)** HeLa cells were transfected with plasmids encoding GFP-fused S proteins from the indicated CoVs and visualized by structured illumination live-cell microscopy.

### Tetherin suppresses the release of Spike (S) into EV-enriched fractions

The host cell restriction factor tetherin (BST2/CD317) is an interferon-stimulated protein (28, 29) with an unique membrane topology, with a N-terminal transmembrane-domain and a C-terminal glycosylphosphatidylinositol (GPI) anchor connected by an ectodomain (30, 31) (Fig. 3A). By insertion of its membrane embedded domains in nascent virions that are budding from the plasma membrane, tetherin inhibits the release of many enveloped viruses (25, 32–36). Since its restriction does not rely on the recognition of specific viral proteins or motifs but rather on the physical retention of budding particles at cellular membranes, it also suppresses EV release (37, 38), including EBOV GP virosome formation (9). Therefore, we thought to utilize tetherin as a tool in order to investigate if S detected in 21K-enriched fractions is incorporated into EVs. For this, HEK293T cells were transfected to express SARS-CoV or SARS-CoV-2 S with or without tetherin and we monitored the amount of S in cells and 21K EV fractions by Western blot analysis (Fig. 3B). This revealed that S-release in 21K EV fractions was sensitive towards inhibition imposed by tetherin (Fig. 3B). Furthermore, functional knockout of endogenous tetherin in two established polyclonal HeLa tetherin-KO cells (25), showed a trend towards higher S levels in 21K EV fractions. Hence, functional suppression of S release imposed by tetherin is a finding supportive for EV-associated S in transfected HEK293T and HeLa cells.

**Figure 3.**
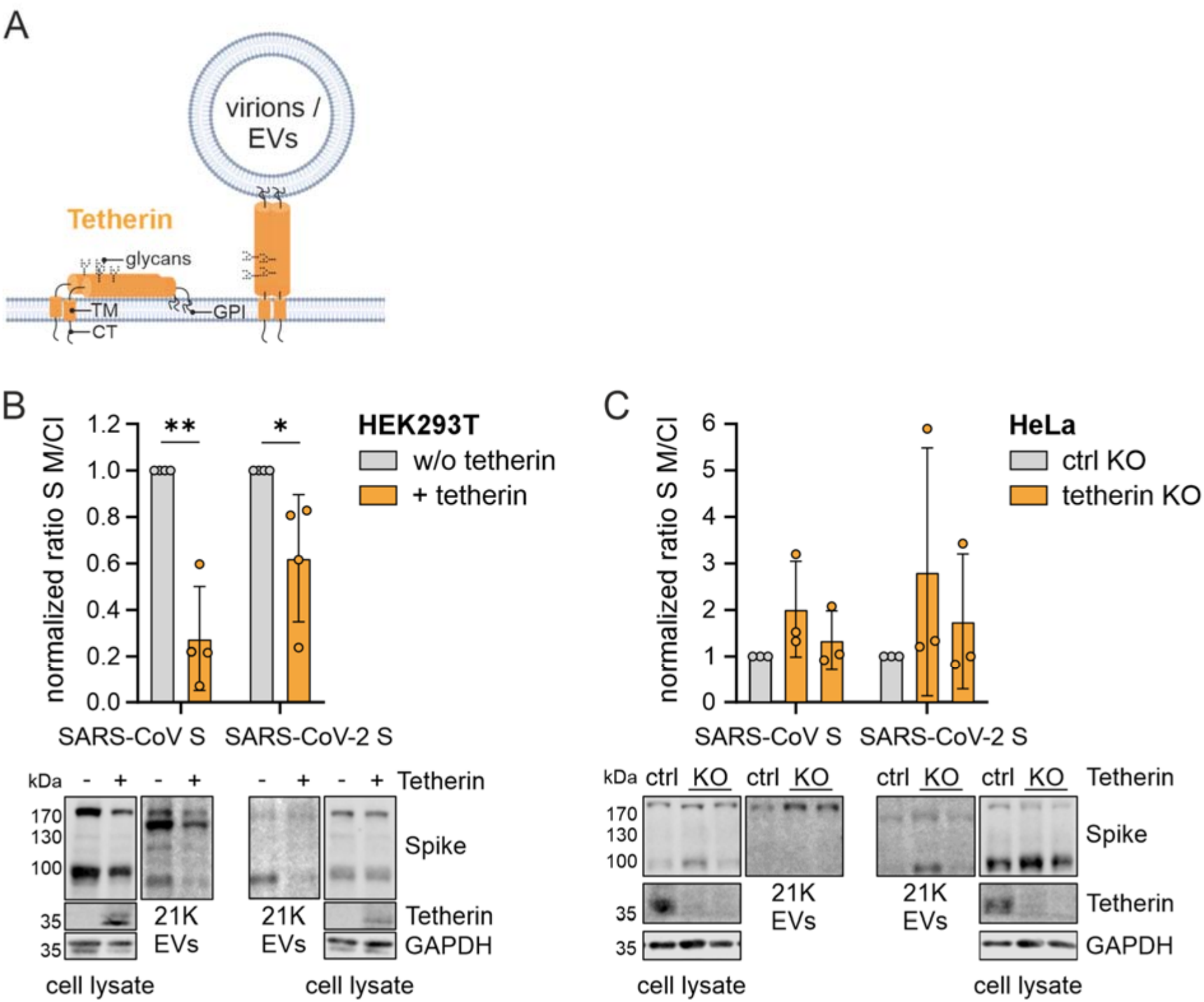
Tetherin restricts the release of SARS-CoV and SARS-CoV-2 Spike (S)-containing extracellular vesicles. **(A)** Schematic representation of tetherin (BST2/CD317) structure and function. Tetherin contains a transmembrane domain (TM) and a glycosylphosphatidylinositol (GPI) anchor connected by a glycosylated ectodomain and forms homodimers that retain budding virions and EVs at the cell surface. Created with BioRender.com. **(B)** HEK293T cells were co-transfected with SARS-CoV S or SARS-CoV-2 S and either control or tetherin-expressing vectors. At 48 h post-transfection (h.p.t.), cell lysates and 21K EV-enriched fractions were analyzed by Western blotting. S release was quantified as the ratio of S signal in the 21K EV-enriched fraction to that in the corresponding cell lysate and normalized to the control condition. Representative blots and quantification from n=4 independent experiments are shown. Data are presented as mean +/- SD and statistical significance was assessed using multiple unpaired t-tests with Holm-Šídák correction for multiple comparisons (*p<0.05, ** p<0.01). **(C)** Control HeLa cells and two polyclonal tetherin-knockout (KO) cell lines were transfected to express SARS-CoV S or SARS-CoV-2 S. At 48 h.p.t., cell lysates 21K EV-enriched fractions were analyzed by Western blotting. S release was quantified as in (B) and normalized to control HeLa cells. Representative blots and quantification from n=3 independent experiments are shown.

### Cell-type dependent release of mRNA vaccine-produced S-containing EVs

Cell and tissue types can substantially differ in their capability to sustain EV-release. We hence analyzed if the extent of S virosome release is dependent on the cell system employed. Furthermore, we used a physiologically relevant expression system to produce S, the mRNA vaccine Comirnaty, that was extensively used during the SARS-CoV-2 pandemic. Overall, SARS-CoV-2 S expression from cells treated with the mRNA vaccine was higher as compared to cells transfected to express S from plasmids (Fig. 4A and B). Apart from this, there were striking cell type dependent differences in S expression. HEK293T and HeLa cells, two standard cell lines commonly used in cell biology research, showed similar levels of S expressed from transfected plasmids and also transfection rates were comparable (Fig. 4 A, B and C). Conversely, HeLa cells did not produce significant levels of S upon Comirnaty treatment, whereas up to 99 % of HEK293T cells scored S positive (Fig. 4 A and B). More strikingly, Caco-2 cells, a colon carcinoma cell line, did not support S expression at all, whereas A549 adenocarcinoma lung cells, a commonly used model cell line for respiratory virus research, efficiently expressed S post Comirnaty treatment in 99 % of cells similar to HEK293T cells (Fig. 4A and B). A549 and HEK293T cells also supported efficient S release in 21K EV fractions upon Comirnaty treatment, which was more robust when compared to S EV-release from plasmid transfected cells. To exclude that S-containing EVs smaller than those enriched after centrifugation at 21,000 x g are released, we further ultracentrifuged at 100,000 x g. However, S was not detected in any of the resulting 100K EV-enriched fractions (Supplemental Fig. S1). Together, we conclude that cell lines differ in their capability to express and release S and that S expression and EV-associated release is more efficient upon treatment with the SARS-CoV-2 mRNA vaccine Comirnaty.

**Figure 4.**
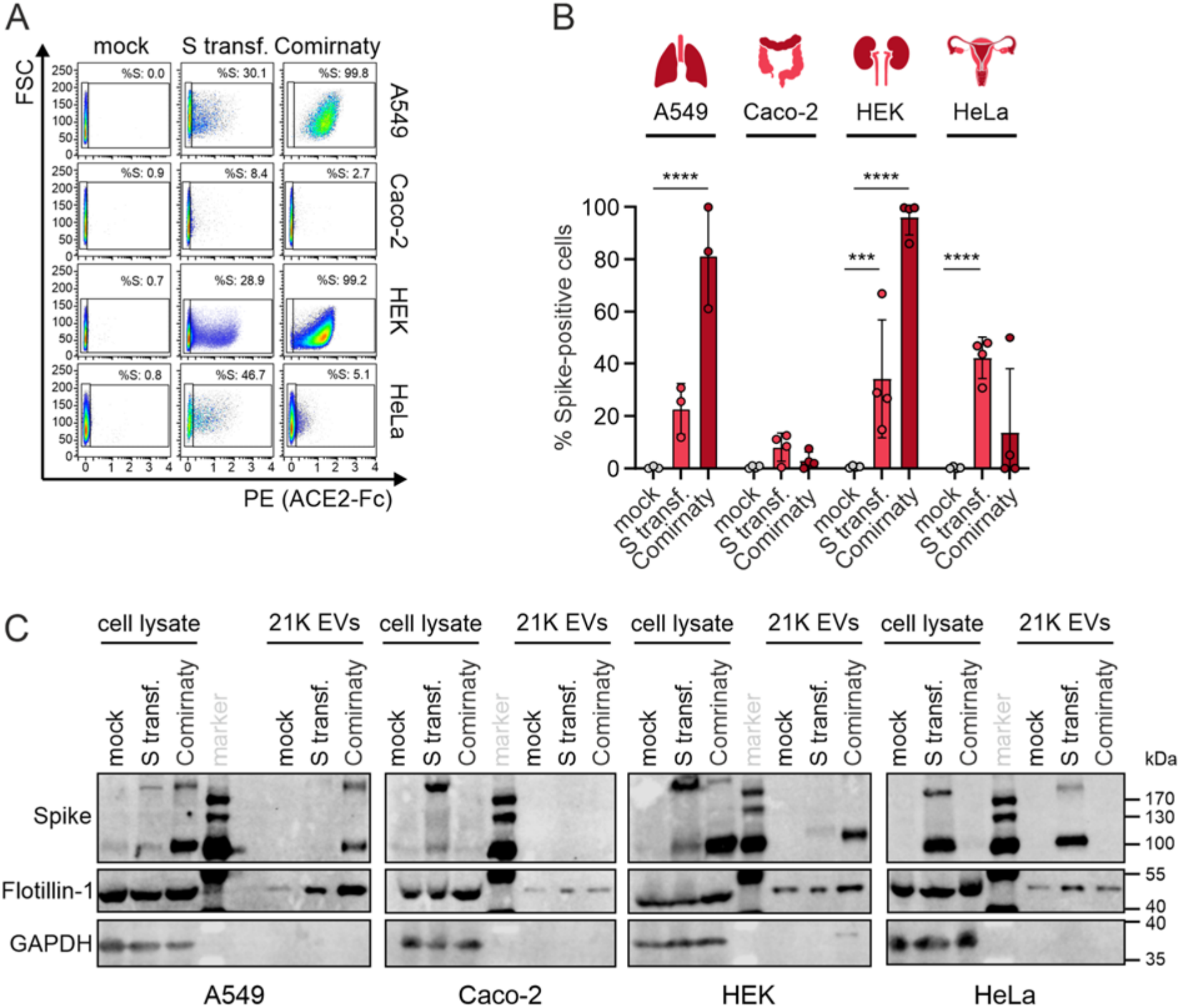
Cell lines differ in SARS-CoV-2 Spike (S) expression following treatment with Comirnaty mRNA vaccine and release S into EV-enriched fractions. A549, Caco-2, HEK293T and HeLa cells were treated with 8 μg of Comirnaty or transfected with a SARS-CoV-2 S-expression vector as a control. At 72 h post-treatment or post-transfection, cells were harvested for flow cytometry or lysed for Western blot analysis. Cell-surface S expression was assessed by flow cytometry using an ACE2-Fc fusion protein. Cell culture supernatants were pre-cleared and centrifuged at 21,000 x g to obtain 21K EV-enriched fractions for Western blot analysis. **(A)** Representative flow cytometry plots showing the percentage of S-positive cells. **(B)** Quantification of S-positive cells from n=3 (A549) or n=4 (Caco-2, HEK293T, HeLa) independent experiments. Data are presented as mean +/- SD. Statistical significance was assessed by two-way ANOVA followed by Tukey’s multiple-comparisons test (***p<0.001, ****p<0.0001). **(C)** Representative Western blots showing S expression in cell lysates and S-associated signals in the corresponding 21K EV-enriched fractions.

### Primary skeletal muscle cells express SARS-CoV-2 S upon Comirnaty treatment

The latter results prompted us to employ primary cells that encounter mRNA after vaccination. We used HFFs (human foreskin fibroblasts) to model fibroblasts, HUVECs (human umbilical vein endothelial cells) to model endothelial cells and skeletal myoblasts as well as myotubes (Supplemental Fig. S2A and B). To assess whether the maturation state of the myotubes influences their response to Comirnaty, myotubes were differentiated in the presence or absence of insulin-like growth factor 1 (IGF-1), which promotes myotube maturation and the development of a more contractile and metabolically active phenotype (22). HFFs and HUVECs did not exert detectable S expression upon Comirnaty treatment (Fig. 5A and B). However, skeletal muscle cells, irrespective of myoblasts or differentiated myotubes, showed readily detectable S, as assessed by flow cytometry (Fig. 5A and B) and immunofluorescence in differentiated myotubes (Fig. 5C). This was not associated with a massive induction of antiviral cytokines even though there was a slight dose dependent increase in interleukin 8 (IL-8) detectable in Comirnaty treated myotubes differentiated in the absence or presence of IGF-1, as well as in IL-1β and IL-12p70 in myotubes differentiated in the presence of IGF-1 (Supplemental Fig. S2 C and D). To assess whether robust S expression was accompanied by the release of S-containing EVs, Western blot analysis from donors exhibiting high cellular S expression in flow cytometry were performed. However, S remained undetectable in the EV fraction (Fig. 5D). Hence, in the primary cell models employed, skeletal muscle cells were the only ones that sustained robust S expression following Comirnaty treatment, while no EV-associated S release was detected under the conditions tested.

**Figure 5.**
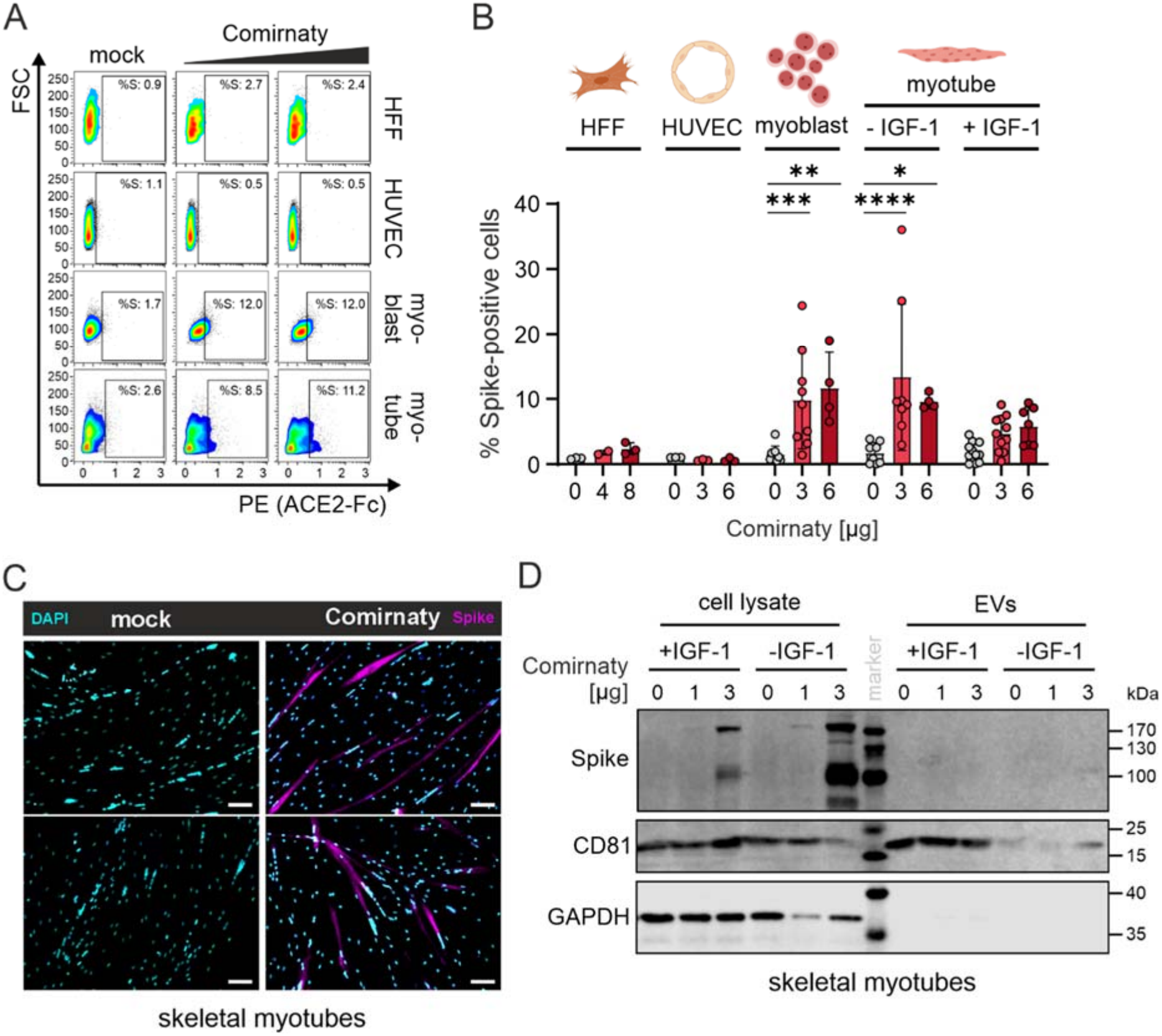
Skeletal myoblasts and myotubes express Spike (S) following treatment with Comirnaty mRNA vaccine but do not release detectable S into EV-enriched fractions. Human foreskin fibroblasts (HFFs), human umbilical vein endothelial cells (HUVECs), skeletal myoblasts, and skeletal myotubes differentiated in the absence or presence of insulin-like growth factor 1 (IGF-1) were treated with the indicated amounts of Comirnaty. At 48 h post-treatment, cells were harvested for flow cytometry. Cell-surface S expression was assessed by flow cytometry using an ACE2-Fc fusion protein. **(A)** Representative flow cytometry plots showing the percentage of S-positive cells. **(B)** Quantification of S-positive cells from n=3 independent experiments (HFFs and HUVECs) or n=4-11 (skeletal myoblasts and myotubes). Data are presented as mean +/- SD. Statistical significance was assessed by two-way ANOVA followed by Dunnett’s multiple-comparisons test (*p<0.05, **p<0.01, ***p<0.001, ****p<0.0001). **(C)** Skeletal myotubes were left untreated or treated with 3 μg of Comirnaty. At 48 h post-treatment, cells were fixed and stained for Spike expression using an anti-S2 antibody. Representative fluorescence microscopy images acquired at 4x magnification are shown. Scale bar, 100 μm. **(D)** Skeletal myotubes were treated with Comirnaty and harvested 48 h post-treatment. Cell lysates and EV-enriched fractions were analyzed by Western blotting. The Western blot is shown for a donor exhibiting high cellular S expression, as determined by flow cytometry, to illustrate the absence of detectable EV-associated S even under conditions of robust cellular S expression.

### S-containing EVs are detected in serum of patients with COVID-19

In addition to vaccination, SARS-CoV-2 infection may induce the release of S-containing EVs from the infected lung into the circulation, especially during conditions of severe COVID-19, when the alveolocapillary membrane, separating infected alveolar cells from the blood stream, is damaged. We hence collected serum samples from COVID-19 patients with mild, moderate or severe (admitted to intensive care unit) disease, classified according to clinical symptoms, oxygen requirements and COVID-19-associated complications. Serum samples were cleared, filtered and fractionated by size-exclusion chromatography (SEC), yielding seven fractions (Fig. 6A). EV enrichment was confirmed by transmission electron microscopy (Fig. 6B). The seven SEC fractions were subjected to nanoparticle tracking analysis (NTA), demonstrating that fractions 2 to 4 contained most particles with the highest abundance of particles in fraction 4 (Fig. 6C). Notably, in sera from ICU admitted patients with severe COVID-19, the amount of particles detected per ml serum was about double the amount of particles as detected when symptoms were mild or moderate (Fig. 6C).

**Figure 6.**
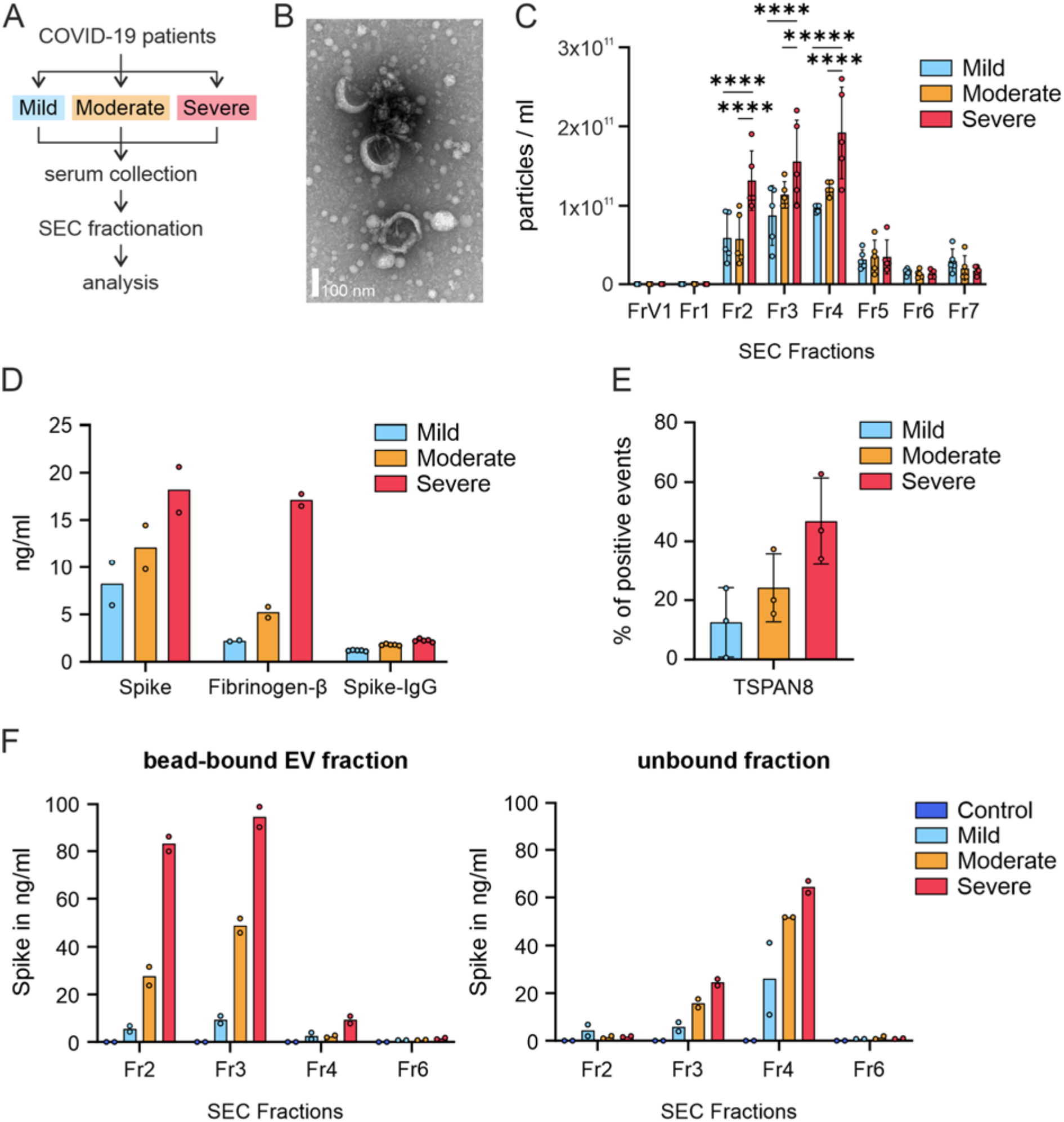
Spike (S)-containing extracellular vesicles (EVs) are detected in the serum of patients with COVID-19. **(A)** Schematic overview of serum sample processing. Serum samples from COVID-19 patients with mild, moderate or severe disease courses were pre-cleared by centrifugation, filtered, and fractionated by size-exclusion chromatography (SEC). Seven fractions were collected for subsequent analysis. **(B)** Representative transmission electron microscopy image of SEC fraction 2 from a patient with severe disease. **(C)** Particle concentrations in the individual SEC fractions (Fr1-Fr7) were determined by nanoparticle tracking analysis (NTA). N=5 donors per group. Statistical significance was assessed by two-way ANOVA followed by Tukey’s multiple comparisons test (****p<0.0001). **(D)** Levels of SARS-CoV-2 S, fibrinogen-β and S-specific IgG were quantified in the pooled SEC fractions Fr2-Fr4 by enzyme-linked immunosorbent assay (ELISA). N=2 (S, fibrinogen-β) or n=5 donors (S-specific IgG) per group. **(E)** Tspan8 levels were analyzed in the pooled SEC fractions Fr2-Fr4 by bead-assisted flow cytometry. N=3 donors per group. **(F)** SEC fractions Fr2-Fr4, as well as Fr6 serving as a control, were incubated with beads from the MACSPlex EV Kit. S levels were subsequently quantified by ELISA in the bead-captured EV fractions (left) and the corresponding unbound fractions (right). N=2 donors per group.

Next, the presence of S in the EV-enriched fractions 2-4 was assessed by ELISA, alongside proteins known to interact with S, including fibrinogen beta (39) and S-specific IgG (Fig. 6D). All three proteins were detected, with increasing levels observed in patients with more severe disease. Moreover, tetraspanin-8 (TSPAN8) levels were elevated in EVs from patients with severe disease (Fig. 6E), which has previously been shown to be increased in SARS-CoV-2-infected airway organoids and was associated with susceptibility to SARS-CoV-2 infection (40).

Likewise, signals for EV-specific markers CD9, CD63 and CD81 generally increased with disease severity (Supplemental Fig. S3), in line with elevated EV-secretion shown by NTA. Similarly, various stem cell, immune cell, platelet or endothelial cell marker showed higher levels in EVs from patients with more severe disease (Supplemental Fig. S3). To investigate whether S was detectable in the bead-bound EV-enriched fractions or in the corresponding unbound particle fraction, we employed ELISA (Fig. 6F). Strikingly, bead-bound S seemed specifically associated with the SEC-fractions 2 and 3, with levels gradually increasing with COVID-19 disease severity, from mild to moderate and severe cases (Fig. 6F). In comparison, S was absent in the unbound fraction 2 while it could be detected in fraction 3 and most abundantly in fraction 4 from patients with varying disease severity (Fig. 6F). No S was detected in samples from control individuals. Hence, bead-bound EV fractions 2 and 3 contained SARS-CoV-2 S at levels that increased with COVID-19 disease severity, whereas non-EV-associated S accumulated predominantly in fraction 4. This data supports the presence of circulating S-containing EVs in COVID-19 patients, with their abundance increasing with disease severity.

## Discussion

In recent years, extracellular vesicles (EVs) became increasingly recognized as important mediators of virus-host interactions. The incorporation of viral envelope glycoproteins into EVs has been shown to modulate antiviral immune responses, potentially promoting viral infection by capturing neutralizing antibodies (9, 16), while also supporting antiviral immunity through the presentation of viral antigens (20, 41, 42). The physiological relevance of these functions may depend on the efficiency of glycoprotein incorporation into EVs. Therefore, we studied the association of coronavirus Spike (S) proteins with EV-enriched fractions, comparing different cellular contexts and sources of Spike expression. Importantly, the identification of tetherin (BST2/CD317) as a factor that suppresses S-EV release, similar to the previously reported inhibition of Ebola-GP EV release (9), suggests that tetherin may be used as a functional tool to investigate the vesicle-association of proteins detected in extracellular fractions. Furthermore, S was detected in EV-enriched fractions following *in vitro* treatment with the Comirnaty mRNA vaccine in some, but not all cellular models expressing S. EV-associated S was also detected in serum samples from patients with COVID-19, with levels increasing with disease severity.

Comparison of extracellular particles enriched by centrifugation at 21,000 x g (21K) from HEK293T cells expressing Zaire ebolavirus glycoprotein (EBOV GP) or SARS-CoV-2 S revealed distinct effects on particle release (Fig. 1). Whereas EBOV GP expression increased both the concentration and mean diameter of particles measured by nanoparticle tracking analysis (NTA), no comparable changes were observed following expression of SARS-CoV-2 S. Although particles enriched and measured under these conditions may comprise EVs as well as non-vesicular extracellular particles (NVEPs), these findings are consistent with previous observations of increased CD81 abundance in the 21K EV-enriched fractions from EBOV GP-expressing cells (9). Conversely, previous studies have similarly reported that SARS-CoV-2 S expression does not substantially alter extracellular particle concentration or size distribution (16, 42).

Previous work demonstrated that EV-associated GP abundance differs between ebolaviruses, with higher levels observed for GP from pathogenic ebolavirus species (9). In contrast, extending our analysis to S proteins from pathogenic betacoronaviruses and seasonal alphacoronaviruses revealed no pronounced differences in S abundance within EV-enriched fractions (Fig. 2A). Despite the semiquantitative nature of Western blot analysis, EBOV GP appeared more abundant in the 21K EV-enriched fraction than SARS-CoV-2 S (Fig. 1E), suggesting different efficiencies of EV incorporation of these glycoproteins. To investigate whether the membrane-anchoring region of EBOV GP contributes to its enrichment in extracellular particles, the S2 domain of SARS-CoV-2 was replaced with EBOV GP2. However, this substitution did not increase the abundance of the chimeric protein in 21K EV-enriched fractions, indicating that GP2 alone is not sufficient to enhance EV incorporation under the conditions tested. This observation is consistent with the finding that the GP1 receptor-binding domain contributes to the enrichment of EBOV GP in EVs (9).

To analyze whether S is incorporated into EVs rather than merely co-isolated with EV-enriched fractions, tetherin overexpression and knockout experiments were employed. Tetherin, also known as BST2 or CD317, has previously been shown to not only restrict the release of a broad range of enveloped viruses (29, 43–45), including coronaviruses (25, 36, 46, 47), but has additionally been reported to retain exosomes at the plasma membrane (37, 38). Importantly, tetherin does not appear to recognize specific viral sequences. This is supported by the observation that even an entirely artificial tetherin-like protein was sufficient to restrict HIV-1 particle release (32). This suggests that tetherin primarily acts through its membrane topology by physically retaining membrane-enclosed particles budding from cellular membranes. Its activity is therefore likely to depend predominantly on tetherin abundance, which is increased by IFN, and membrane localization. Accordingly, the restriction of S-containing EVs by tetherin observed in our study (Fig. 3) is unlikely to result from specific recognition of the S protein itself, but rather from the association of S with EVs. These findings therefore provide additional evidence for the incorporation of S into EVs and further suggest that modulation of tetherin expression may represent a useful experimental approach to distinguish EV-incorporated proteins from soluble or otherwise non-vesicular secreted proteins. Furthermore, it is tempting to speculate whether altering the subcellular localization of tetherin, either through viral proteins such as HIV-1 Vpu (48) or through mutations affecting tetherin trafficking, such as Y6A/Y8A (49), could enable the selective restriction of membranous vesicles released from distinct cellular compartments. Such an approach might help to further elucidate the contribution of different vesicle biogenesis pathways to EV release and provide a means of selectively modulating distinct EV populations.

SARS-CoV-2 encodes several proteins capable of counteracting tetherin, including S, ORF7a and ORF3a. These proteins employ different mechanisms, including reduction of cellular tetherin levels, interference in tetherin glycosylation and re-localization of tetherin to late endocytic compartments (25, 46, 47). Previous comparisons further demonstrated that SARS-CoV-2 S reduces total tetherin levels more efficiently than SARS-CoV S (25). This stronger tetherin antagonism may explain why tetherin restricted SARS-CoV-2 S-containing EVs less efficiently than EVs containing SARS-CoV S (Fig. 3B).

Several studies have demonstrated the potential of EVs carrying SARS-CoV-2 S or S-derived antigens to elicit antigen-specific immune responses. EVs displaying either the S receptor-binding domain or an antigenic region of the nucleocapsid protein induced a broad and potent immunity in mice (20). Similarly, targeted incorporation of S into EVs through fusion to ESCRT- and ALIX-binding domains, or its presentation on 60 nm nanoparticles, resulted in enhanced T- and B-cell responses compared to soluble S in mice (50). Mechanistically, S-containing EVs were shown to be efficiently taken up by antigen-presenting cells, like monocytes, dendritic cells and B cells (42). Moreover, the membrane-associated presentation of S on EVs may preserve a conformation resembling that on viral particles, potentially contributing to their immunogenicity. Despite these studies demonstrating the immunogenic potential of EV-associated S, little is known about the extent to which S-containing EVs are released following administration of currently used mRNA vaccines. To our knowledge, the only study addressing this question was published by Bansal et al., who detected SARS-CoV-2 S in exosomes enriched from plasma collected 14 days after the first mRNA vaccine dose, as well as 14 days and four months after the second dose (51).

Here, we assessed whether S is incorporated into EVs following *in vitro* treatment with the Comirnaty mRNA vaccine in different cellular models (Fig. 4 and 5). Among the cell types investigated, S expression was detected in HEK293T and A549 cells, as well as in primary human skeletal myoblasts and myotubes, whereas no detectable S expression was observed in Caco-2, HeLa, HFF or HUVEC cells. Cell-type specific differences in S expression following Comirnaty treatment were reported in AC16 cardiomyocytes, HEK293 and HeLa cells (52). While AC16 and HEK293 cells showed robust S expression, only low levels were detected in HeLa cells. The authors further observed a pronounced induction of IFIT1 and RIG-I in HeLa cells, but not in AC16 or HEK293 cells, implying that differences in innate immune sensing and antiviral responses might contribute to the observed variation in S expression (52). In another study, the effects of Comirnaty treatment on primary myogenic progenitors, myotubes, 3D muscle-like tissue and human fibroblasts were studied (53). In contrast to our findings, S expression was detected only in primary human fibroblasts, but not in the investigated muscle cell models. Interestingly, RIG-I and MDA5 were induced in the muscle cell models, but not in fibroblasts, further suggesting a potential contribution of cell-type-specific innate immune responses to differences in vaccine-derived S expression. In addition, Comirnaty treatment of myotubes induced the expression of IL-8, IP-10 and RANTES (53). In our experiments, we similarly observed increased IL-8 levels following Comirnaty treatment, whereas IP-10 remained below the detection limit of our assay, consistent with the comparatively low concentrations reported before (53). Importantly, the cellular distribution of lipid nanoparticle (LNP)-encapsulated mRNA *in vivo* is likely more complex than can be reproduced in individual cell culture models. Following intramuscular injection of LNP-mRNA in mice, mRNA was found to be enriched in stromal cell populations, including endothelial cells and fibroblasts, while comparatively lower levels were detected in muscle cells (54). These findings highlight the importance of the cellular context and the limitations of *in vitro* models in recapitulating vaccine uptake *in vivo*.

Despite these limitations, our experiments revealed important differences between cell types not only in S expression but also in its association with EV-enriched fractions. Notably, S could not be detected in EV-enriched fractions from myoblasts and myotubes, even when they showed robust cellular S expression (Fig. 5D). In contrast, S was detected in EV-enriched fractions released from Comirnaty-treated A549 and HEK293T cells. Interestingly, although Caco-2 and HeLa cells did not show detectable S expression following Comirnaty treatment, both cell lines expressed S upon transfection with an S-encoding plasmid. However, while S was detected in EV-enriched fractions from HeLa cells, this was not the case for Caco-2 cells (Fig. 4C). Together, these findings suggest that cellular S expression alone is insufficient to predict its association with released EVs and that additional cell-type-specific factors may influence the release of S-containing EVs. Among the cell lines investigated, Caco-2 cells are the only ones showing robust expression of the SARS-CoV-2 entry receptor ACE2 (55). It is therefore tempting to speculate that interactions between S displayed on EVs and ACE2 on the producer cells might promote the retention or reuptake of S-containing EVs, thereby reducing their abundance in the extracellular environment. Although this hypothesis remains to be investigated, our data suggests that detection of S-containing EVs may depend not only on their release but also on cell-type-specific mechanisms regulating their retention or uptake. Altogether, we show that S-containing EVs can be released following *in vitro* mRNA vaccine treatment, but that their release is strongly cell-type-dependent. Notably, no S-containing EVs were detected in primary muscle cells, leaving the extent of their release *in vivo* unclear. Considering the efficient uptake of S-containing EVs by antigen-presenting cells (42) and their potential interactions with ACE2-expressing cells, it is conceivable that, if released *in vivo*, these vesicles could contribute to local immune responses without necessarily accumulating to detectable levels in the circulation.

In serum from patients with COVID-19, we detected S associated with EV-enriched fractions, with the highest levels observed in patients with severe disease requiring intensive care (Fig. 6D). This finding complements previous reports linking circulating S-positive EVs to subsequent disease progression, impaired respiratory function and adverse clinical outcomes (17, 56). Moreover, EV-associated S has been detected in children with severe COVID-19 and multisystem inflammatory syndrome, as well as in individuals with post-acute sequelae of COVID-19 (57, 58). Notably, the increased levels of S in EV-enriched fractions in our study were accompanied by an increased particle concentration in patients with severe diseases (Fig. 6B), consistent with previous observations (59).

Our study extends these findings by characterizing the distribution of circulating S across SEC fractions to distinguish between S on immunocaptured EVs and S associated with the unbound fraction. This distinction is particularly relevant given the reported pooled prevalence of SARS-CoV-2 viraemia of 34% and its association with disease severity (60), and the similar sizes of SARS-CoV-2 virions and EVs. We therefore combined SEC with bead-based EV immunocapturing followed by S-specific ELISA. Bead-bound S was predominantly detected in fractions 2 and 3, while unbound S was mainly detected in fraction 4 (Fig. 6F). This suggests that circulating S exists in different forms, including association with EVs, while unbound S might derive from viral particles or S-containing protein complexes. Of note, although immunocapture increases the specificity of EV enrichment, complete exclusion of viral particles cannot be guaranteed, especially since SARS-CoV-2 is an enveloped virus and uses the host cell membranes, which could be also positive for common EV markers.

Although previous studies have demonstrated that S-containing EVs can promote antigen-specific immune responses, most publications, including ours, find an association with disease severity, suggesting that these effects do not necessarily translate into a protective outcome *in vivo*. Instead, these vesicles might contribute to excessive inflammation, as EVs from patients with severe COVID-19 have been shown to promote inflammatory responses and endothelial injury (61–63). Alternatively, increased circulating S-associated EVs might reflect enhanced vascular permeability and disruption of the alveolar-capillary barrier in severe disease (64, 65), allowing locally released EVs to enter the bloodstream (65).

Together, our findings demonstrate that the incorporation of viral glycoproteins into EVs depends on an interplay between the properties of the viral glycoprotein itself, the cellular context and host factors such as tetherin. We provide evidence for the release of S-containing EVs following *in vitro* mRNA vaccine treatment and for their presence in the circulation of patients with COVID-19, with increasing abundance associated with disease severity. These findings raise important questions regarding the biological relevance of S-containing EVs, which may contribute to the induction of antigen-specific immune responses following mRNA vaccination or exacerbate systemic inflammation and pathogenesis during COVID-19. Alternatively, their increased abundance in the circulation of patients with severe COVID-19 may primarily reflect the disruption of the alveolar-capillary barrier. Further studies are needed to understand the extent to which S-containing EVs contribute to local or systemic immunological responses or pathological processes.

## Acknowledgments

We thank all donors and patients who contributed with samples to this study and made this research possible. We acknowledge Maike Hofmann, Annegrit Decker and Maryam Barsch for support with patient sample acquisition and processing (Gastroenterology, Medical Center Freiburg). We thank Ruth Ley for providing access to the ZetaView instrument, and Guillermo Luque and Heike Budde for their technical support and assistance (Max Planck Institute for Biology, Tübingen). We further thank Janis Müller for advice and discussion (Institute for Virology, University Marburg), Daniel Sauter for the kind gift of reagents (Institute for Medical Virology, Tübingen) and Latifa Zekri for kindly providing the ACE2-Fc fusion protein (Clinical Collaboration Unit Translational Immunology, University Hospital Tübingen).

## Author Contributions

EH, SK, RM, AY, IN and MS. designed experiments. EH performed most of the experiments supported by SK, SS, RM, DH, AY and SD. EH, SK, SS, MES, RM, AY, IN and MS analyzed the data. SD, JS, BB, CW, IN and MS contributed reagents, funding and analysis tools. JS and BB acquired and processed patient samples for EV isolation. MS conceived the overall study. EH and MS prepared the first manuscript draft. All authors read and approved the final manuscript.

## Ethics Statement

In this study human-derived samples were used, which were donated by donors and patients in accordance with the principles of the Declaration of Helsinki and the respective institutional ethics committees. Collection of human muscle biopsies for the isolation of satellite cells were approved by the Ethics Committee of the University of Tübingen (approval no. 446/2016BO2). Biobanking of serum samples for COVID-19 patients and control donors was approved by the Ethics Committee of the Albert-Ludwigs-University Freiburg, Germany (approval no. 322/20). Written informed consent was obtained from all participants prior to sample collection.

## Data Availability Statement

All data supporting the findings of this study are included in the main and supplementary figures.

---

**Supplementary Figure S1.**
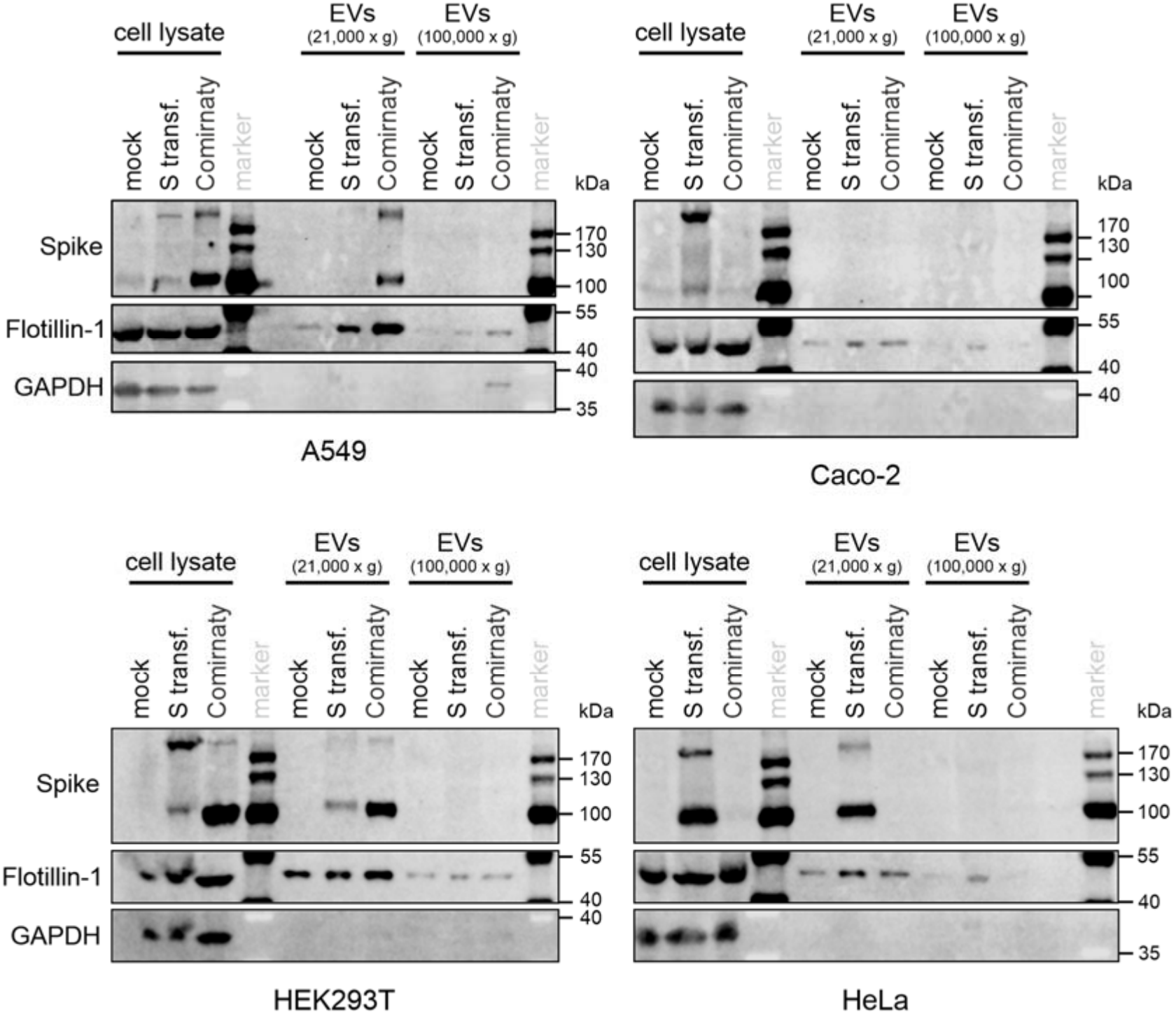
Detection of SARS-CoV-2 Spike (S) after Comirnaty treatment in extracellular vesicle (EV)-enriched fractions following sequential centrifugation. A549, Caco-2, HEK293T and HeLa cells were treated with 8 μg of Comirnaty or transfected with a SARS-CoV-2 S-expression vector as a control. At 72 h post-treatment or post-transfection, cell culture supernatants were collected, pre-cleared, and centrifuged at 21,000 x g. The resulting supernatants were subsequently centrifuged at 100,000 x g. Representative Western blots showing S in the cell lysates, the 21K and 100K EV-enriched fractions are presented.

**Supplementary Figure S2.**
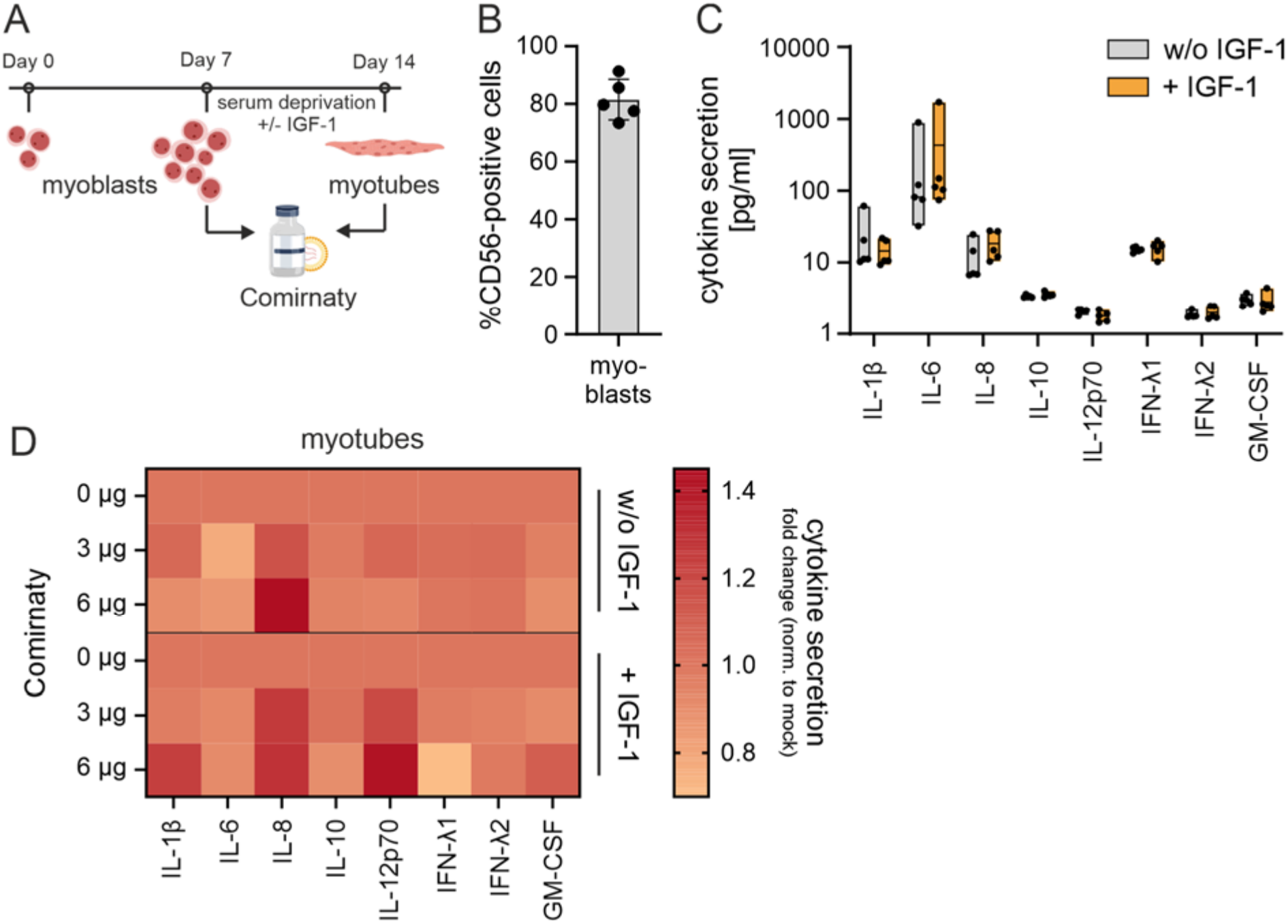
Cytokine secretion by skeletal myotubes following treatment with Comirnaty mRNA vaccine. **(A)** Schematic representation of myoblast expansion and myotube differentiation. Skeletal myoblasts were expanded for 7 days and subsequently treated with Comirnaty. Skeletal myotubes were differentiated from confluent myoblasts for 7 days by serum deprivation in the absence or presence of insulin-like growth factor 1 (IGF-1), followed by Comirnaty treatment. **(B)** Confluent myoblasts were stained for the cell-surface marker CD56 and analyzed by flow cytometry. Data are presented as mean percentages of CD56-positive cells +/- SD (n=5). **(C, D)** Skeletal myotubes differentiated in the absence or presence of IGF-1 were treated with Comirnaty for 48 h. Cell culture supernatants were collected and cytokine concentrations were determined using the LEGENDplex Anti-Virus Response Panel (Miltenyi) by bead-based flow cytometry. Only cytokines with concentrations within the quantifiable range of the standard curve are shown. IFN-α2, IFN-β, IFN-γ, IP-10 and TNF-α were below the detection limit. **(C)** Basal cytokine concentrations (pg/ml) in supernatants of untreated myotubes differentiated in the absence or presence of IGF-1. Data are presented as floating bars indicating the minimum and maximum, with horizontal lines representing the median (n=5). **(D)** Cytokine concentrations in supernatants of Comirnaty-treated myotubes were normalized to the corresponding untreated controls. Median fold change relative to untreated controls are presented as a heatmap (n=5).

**Supplementary Figure S3.**
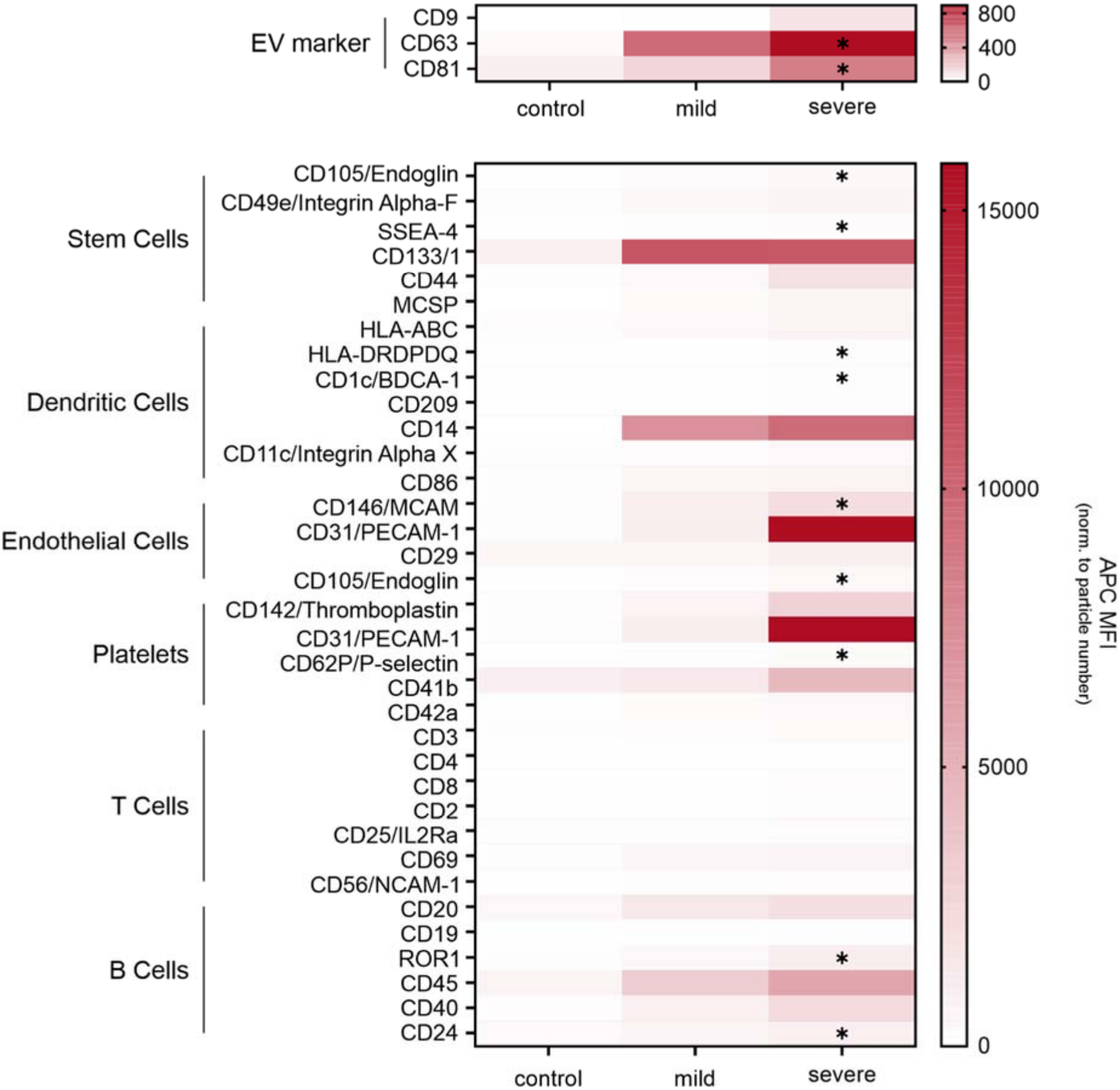
Surface protein profiles of serum-derived extracellular vesicles from patients with COVID-19. Serum samples from patients with mild or severe COVID-19 (n=3 per group) were fractionated by size-exclusion chromatography and fractions 2-4 were subjected to EV surface marker profiling using the MACSPlex EV Kit. Heatmaps depict the fluorescence intensities of the indicated surface markers normalized to particle numbers. Statistical significance was assessed using the Kruskal-Wallis test followed by Dunn’s multiple comparisons test (*p<0.05).

